# Testing operational degree-day forecasts of *Lobesia botrana* flights with grower trap networks and weather-station data in central-western Argentina

**DOI:** 10.64898/2026.12.03.771078

**Authors:** Humberto Debat, Gabriela Acosta, Lucas Resa, Sebastián Gómez Talquenca

## Abstract

The European grapevine moth, Lobesia botrana (Denis & Schiffermüller) (Lepidoptera: Tortricidae), is managed in central-western Argentina by area-wide containment, and insecticides are timed with degree-day forecasts. We tested the two threshold sets fitted for Mendoza against 77 trap-seasons from commercial vineyards (2018–19 to 2020–21), using daily temperature from weather stations, NASA POWER and ERA5-Land. Observed peaks were assigned to flights with the official alert calendar, independently of the model. With station temperature accumulated from 1 July, the more recent set anticipated the second to fourth flights by a median of 34 days (interquartile range 29–42; n = 22), and every forecast was early. Pairing each peak with the nearest forecast instead assigned peaks to the wrong flight and reduced this bias to a few days. An earlier threshold set from the same group, fitted with the daily mean from 1 July, came within a median of 2 days only when accumulation started on 1 September, with the sine method or the daily mean, and thresholds re-estimated from our trap data (1,208, 2,039 and 2,882 degree-days for flights 2–4) differed from it by less than 40 degree-days. The official alerts began a median of 4 days after the observed peaks. ERA5-Land was colder than the stations, so the early bias lies in the threshold set and its accumulation rule rather than in the reanalysis. Capture rates were not clearly associated with the surrounding cover of perennial crops, distance from the site of first detection or number of sprays. Threshold sets should be distributed with the temperature source and accumulation rule used to fit them.

## 1. Introduction

Lobesia botrana (Denis & Schiffermüller) (Lepidoptera: Tortricidae) is the main insect pest of grapevine in Europe and the Mediterranean, where its larvae damage flowers and berries directly and open them to bunch rots (Ioriatti et al., 2011; Benelli et al., 2023a). The moth was detected in Chile in 2008, in California in 2009 and in Mendoza, Argentina, in 2010 (Heit et al., 2019; Taret et al., 2021). The responses diverged. In California, intensive pheromone trapping, wide regulatory radii, mating disruption and insecticide programmes led to eradication by 2016 (Simmons et al., 2021). In Chile and Argentina the pest became established over large areas, and the national programmes moved to area-wide containment combining mating disruption, insecticides and movement controls on grapes, bins and equipment (Benelli et al., 2023a, 2023b).

In Argentina, the Servicio Nacional de Sanidad y Calidad Agroalimentaria (SENASA) and the provincial plant-protection agencies (in Mendoza, the Instituto de Sanidad y Calidad Agropecuaria Mendoza, ISCAMEN) defined quarantine and contingency areas from trap detections during the study period, and listed districts and trap coordinates in the annexes of periodic dispositions (SENASA, 2012, 2019). A new national programme replaced that framework in 2025 (SENASA, 2025), and its rules were consolidated in 2026 (SENASA, 2026). The underlying registers, about 1,000 official traps in Mendoza in 2011–2014 (Heit et al., 2019), are not open.

The timing of control depends on phenology forecasts. L. botrana completes three to four generations a year in Mendoza, and its male flights are forecast from degree-days above a lower threshold of 7 °C, an approach with a long record in Europe (Milonas et al., 2001; Moravie et al., 2006; Gallardo et al., 2009; Amo-Salas et al., 2011). The same group fitted two threshold sets for Mendoza from the official trap network of 2011–2014: 444, 1,212, 2,078 and 2,905 degree-days for 50% emergence of flights 1–4 (Heit et al., 2015) and 249, 860, 1,671 and 2,336 degree-days (Heit et al., 2019). Both used daily temperature interpolated at 2 km from 124 weather stations. The first was accumulated with the daily mean from 1 July; the second, according to its methods, with the simple sine method from 1 September, although its abstract gives 1 July. In one Maipú vineyard, a model based on in-vineyard temperature and the degree-day formula of Touzeau (lower threshold 10 °C, from 1 July) placed the flights on 18–20 October, in the first ten days of December, in mid- to late January and in mid-February (Dagatti & Becerra, 2015). Such models are empirical (Ioriatti et al., 2012). They are sensitive to the temperature input and to the way degree-days are accumulated (Roltsch et al., 1999), and gridded products represent temperature poorly in complex terrain (Zhao et al., 2023). Independent trap series to test them are rare, and the way observed peaks are matched to forecast flights, which decides the size of the apparent error, is seldom reported.

We evaluate these forecasts under operational conditions with three seasons of pheromone-trap captures in commercial vineyards of Mendoza and San Juan. Flight peaks were identified independently of the model and compared with forecasts from both threshold sets, two start dates and two calculation methods of accumulation, and three temperature sources; the same peaks served to evaluate the official alerts and to re-estimate local thresholds. Comparing ERA5-Land and NASA POWER with station records in the oases tests whether the temperature input or the threshold set explains the forecast error. We also describe the regional distribution of capture rates and its spatial correlates and, as context, the regulatory setting recorded in two national quarantine dispositions (Appendix S1).

## 2. Materials and methods

### 2.1 Study area

The irrigated oases of Mendoza lie at 600–1,500 m on the piedmont east of the Andes and held 142,785 ha of vines in 2024, about 71% of the Argentine vineyard area (INV, 2025). The study covers the northern (Lavalle, Las Heras, Guaymallén), central (Maipú, Luján de Cuyo), eastern (San Martín, Junín, Rivadavia, Santa Rosa, La Paz), Uco Valley (Tupungato, Tunuyán, San Carlos) and southern (San Rafael, General Alvear) oases of Mendoza, the Tulum valley of San Juan and, for trapping only, the Tinogasta and Santa María valleys of Catamarca. Irrigated perennial crops were mapped from Sentinel-2 Level-2A imagery (Earth Search catalogue) as pixels dormant in winter (median NDVI below 0.22 in July–August 2023) and green in every summer of 2022–2025 (median January–February NDVI of 0.35–0.80, above 0.30 in each year and more than 0.18 above the winter value); this perennial-crop mask, which also includes other deciduous orchards, was used as the base map (40 m, province-wide) and to compute the cover of perennial crops around traps (20 m).

### 2.2 Pheromone-trap network

Trap records were provided by the regional bioeconomy project on biotechnological management of L. botrana in Cuyo (Centros de Desarrollo Vitícola, Corporación Vitivinícola Argentina (COVIAR) and the Mendoza experimental station of the Instituto Nacional de Tecnología Agropecuaria (INTA EEA Mendoza)). Delta traps baited with sex pheromone were installed in commercial vineyards whose growers kept their own insecticide programmes; each trap location was recorded as a georeferenced placemark. Traps were read twice a week in 2018–19 and 2020–21 and weekly in 2019–20, with pheromone dispensers and sticky floors replaced at intervals. In Mendoza, deployment began on 19 November 2018, 9–30 November 2019 and 24 September 2020, so only the 2020–21 season covers the first flight; in San Juan the 2019–20 traps were installed on 30 December. The records comprise 77 trap-seasons at 70 locations (65 georeferenced) in the northern, central (Maipú–Luján), eastern, Uco Valley and southern (San Rafael) oases of Mendoza, the Tulum valley of San Juan and, in 2020–21, ten vineyards in Tinogasta and Santa María (Catamarca).

The hand-kept spreadsheets were transcribed into a single table of trap, date and number of males, using the raw counts rather than the cumulative columns. Readings within each trap were ordered by date, and readings without a usable date were discarded. Five traps without coordinates were retained for timing but excluded from spatial analyses. Growers’ names were replaced by pseudonymous codes. The number of insecticide applications was counted for each vineyard and season from the same project’s spreadsheets, which also record the official flight alerts issued to growers in Mendoza and San Juan in each season.

### 2.3 Flight peaks, forecasts and official alerts

Each count was divided by the days since the previous reading to give a capture rate (moths trap⁻¹ d⁻¹), spread uniformly over that interval, averaged across the active traps of each region and smoothed with a 15-day centred moving window. Local maxima above 15% of the seasonal maximum, at least 20 days apart and more than 7 days after the first reading, were taken as flight peaks. They were assigned to flights without reference to the degree-day model, using the start dates of the official alerts as a calendar: each peak went to the flight whose alert began nearest, within 30 days, and each flight received at most one peak, the highest in its window. The alerts distinguish Mendoza from San Juan and, from 2019–20, the areas north and south of the Mendoza River. The northern and eastern oases were matched to the northern alerts, the Uco Valley to its own third-flight alert of 2020–21, and Maipú–Luján, which straddles the river, to a window from the northern start to the southern end. Where no alert was issued (all fourth flights and, in some seasons, the first), fixed dates were used (15 October, 5 December, 28 January and 5 March); the first three lie within a week of the mean alert starts for flights 1–3, and the fourth was set five weeks after the third. The first flight was observed only in the Uco Valley, because traps were installed after it in 2018–19 and 2019–20 and captures in Maipú–Luján were already falling at the first reading of 2020–21.

Forecast dates of 50% male emergence were computed with both threshold sets (Heit et al., 2015, 2019), a lower threshold of 7 °C and two accumulation rules: the daily mean from 1 July, and the simple sine method (Baskerville & Emin, 1969) from 1 September. Temperature came from the synoptic station nearest each region (Mendoza Aero for the northern oasis and Maipú–Luján, San Martín for the eastern oasis and San Juan Aero for the Tulum valley; Section 2.6) and from NASA POWER at the same points.

The Uco Valley has no station. Its NASA POWER cell extends over the Andean front and is too cold for the vineyards (Section 2.5), so Uco forecasts appear in Figure 1 but not in the summaries in the text. The offset was the observed peak minus the forecast date, so positive values mean early forecasts; for the alerts it was the peak minus the start of the alert window, and absolute errors of alerts and forecasts for the same flights were compared with the Wilcoxon signed-rank test. Robustness was assessed by changing the peak threshold (10–20%), the assignment window (±30 to ±60 days) and the assignment rule (nearest forecast, or the fixed dates alone), and by replacing each peak with the date of 50% cumulative capture within its flight (Table S1; Appendix S2). The degree-days at observed peaks of flights 2–4 were taken as estimates of 50% emergence; their medians gave local thresholds, validated by leaving out one region, and separately one season, at a time. Checks of the smoothing window, an upper temperature cut-off, the start date and calculation method, and the weighting of traps are in Appendix S2.

**Figure 1.**
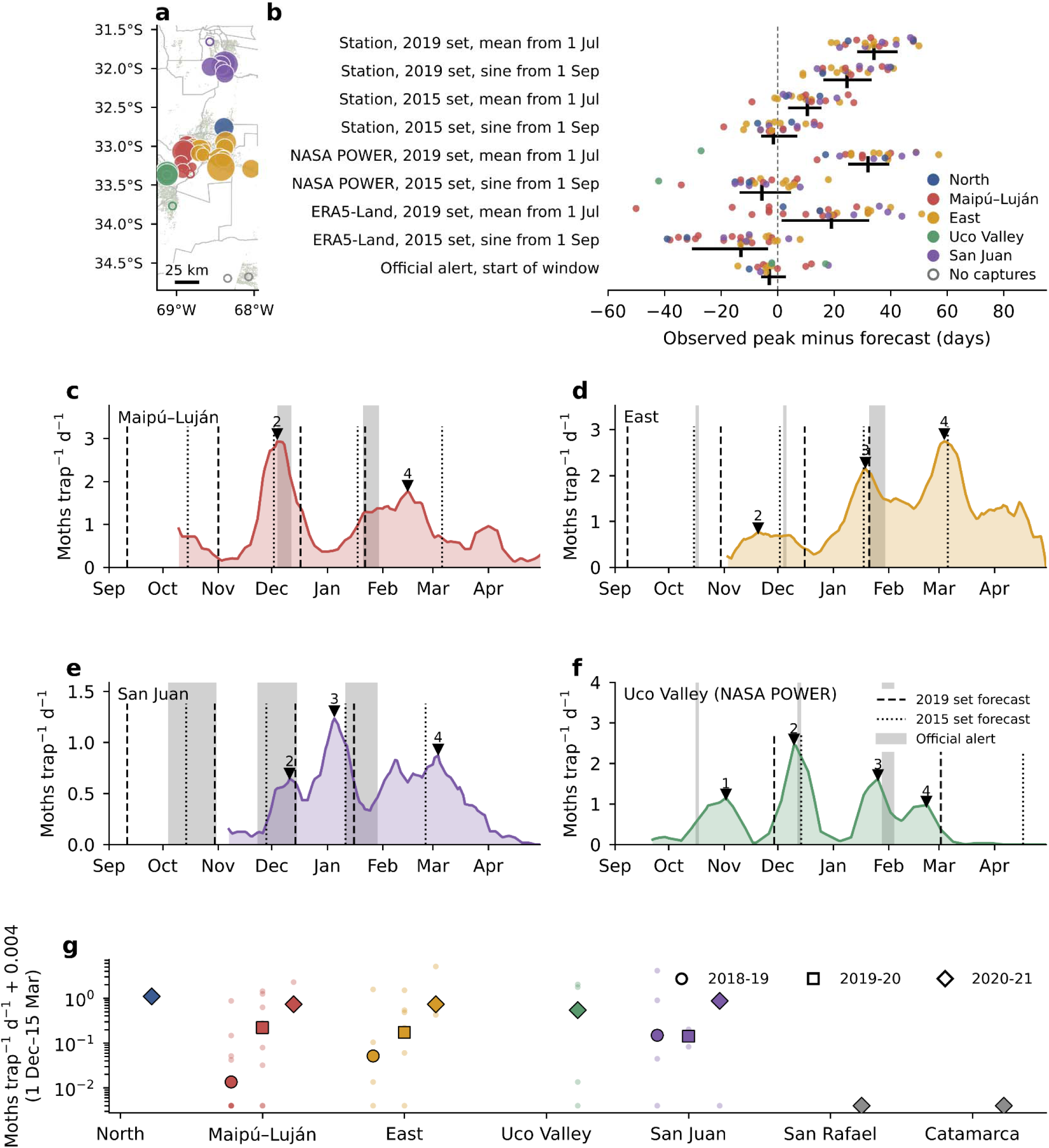
Pheromone-trap monitoring of Lobesia botrana in commercial vineyards and degree-day forecasts, 2018–19 to 2020–21. (a) Trap locations over the irrigated perennial-crop mask (grey) and department boundaries. Colours denote regions as keyed in (b) and are used in the same way in all panels. Symbol area scales with the highest seasonal capture rate between 1 December and 15 March, and open circles mark traps with no captures. Catamarca (ten traps, no captures) lies outside the map. Scale bar 25 km. (b) Observed peak minus forecast date for each region, season and flight, for selected combinations of temperature input, threshold set and accumulation rule, and for the start of the official alert window; positive values are early forecasts. NASA POWER rows include the Uco Valley flights (green), which are excluded from the summaries in the text. ERA5-Land uses the grid cell of the nearest station without elevation adjustment and is shown for the 22 peaks in regions with a station. Bars show the interquartile range and vertical ticks the median. (c–f) Mean capture rate in 2020–21, smoothed over 15 days, in four regions; triangles mark the peaks assigned to flights (numbers), dashed lines the forecasts of the 2019 thresholds accumulated from 1 July, dotted lines those of the 2015 thresholds accumulated with the sine method from 1 September, and grey bands the official alerts. The Uco Valley has no weather station and is forecast with NASA POWER. (g) Capture rate between 1 December and 15 March of each trap-season (small dots; logarithmic scale, with 0.004, less than half the lowest non-zero rate of 0.0095, added so that zeros can be shown) and regional medians (large symbols) by season; the monitored vineyards differ between seasons.

### 2.4 Spatial correlates of capture

Capture rates were modelled with a negative binomial generalised linear mixed model (glmmTMB; Brooks et al., 2017) of the number of males caught between 1 December and 15 March, a window sampled in all seasons, with the logarithm of trap-days in that window as an offset, a random intercept for vineyard, season as a fixed effect (three levels are too few to estimate a variance), and as standardised fixed effects the proportion of irrigated perennial crops within a given radius of the trap, the distance from the centroid of Maipú (the department where the pest was first detected) and the number of insecticide applications. One model was fitted for each radius (0.5, 1, 2 and 3 km; Table S2). Crop cover was computed from the perennial-crop mask of Section 2.1. Catamarca and San Rafael, where no males were caught, were excluded. Because few vineyards were repeated between seasons, Spearman correlations between capture rate and crop cover were also computed within each season.

### 2.5 Long-term thermal time

For the seasons 1981–82 to 2023–24, degree-days above 7 °C accumulated from 1 July to 31 March, and the flight dates forecast by the 2015 thresholds with the sine method from 1 September and by the local thresholds, were computed from NASA POWER daily maximum and minimum temperature (based on MERRA-2, 0.5° × 0.625° grid; NASA Langley Research Center, 2026) for the northern oasis (32.72°S, 68.59°W), the central and eastern oases, which share one grid cell (32.83°S, 68.79°W), San Rafael (34.59°S, 68.40°W) and the Tulum valley (31.57°S, 68.42°W). Two cells were left out. The Uco Valley cell extends over the Andean front and accumulates about 1,040 degree-days to 31 March, far below the vineyards; the cell west of San Juan Aero extends into the Precordillera (mean elevation about 1,340 m) and accumulated 12% fewer degree-days than the station in 2018–2021. Trends were estimated with the Theil–Sen slope (Sen, 1968) and the Mann–Kendall test (Mann, 1945), and seasons from 2014–15 onwards were compared with 1981–82 to 2013–14 and, as a sensitivity check, with 1990–91 to 2013– 14, with the Mann–Whitney test.

### 2.6 Station temperature and forecast sensitivity

Daily maximum and minimum temperature for 1 July 2018 to 30 June 2021 came from five synoptic stations of the Servicio Meteorológico Nacional: Mendoza Aero (northern oasis, 704 m), Mendoza Observatorio (city of Mendoza, 827 m; from December 2019, used only in this section), San Martín (eastern oasis, 653 m), San Juan Aero (Tulum valley, 597 m) and San Rafael Aero (southern oasis, 753 m). Complete series from the provincial and INTA agrometeorological networks were not available for 2018– 2021. Records from the Global Summary of the Day agreed exactly with GHCN-Daily on every day present in both (Menne et al., 2012; NOAA NCEI, 2026). On about half of the days the maximum is derived from synoptic observations rather than read from a maximum thermometer, which tends to underestimate it; GSOD flags these days. Gaps of up to five days (2–20 days per station) were filled by linear interpolation. ERA5-Land (Muñoz-Sabater et al., 2021) values for the cell containing each station were obtained without elevation adjustment (Open-Meteo, 2026), and NASA POWER values for the points of Section 2.3. Station records summarise UTC days (NOAA NCEI, 2026), so the products were compared with them on UTC days, while the forecasts used local days, as an operational user receives them. Mean bias (product minus station), root mean square error and Pearson correlation of daily minimum, maximum and mean temperature were computed on days with station records, without gap filling, for the whole period and for September–March. Forecasts with each input, threshold set and rule were compared between inputs and, for Maipú–Luján in 2020–21, with the observed peaks. As a simple operational correction, ERA5-Land was adjusted by the monthly mean bias estimated at the same station from the other two seasons.

Analyses were run in Python 3.13 (pandas 3.0, McKinney, 2010; NumPy 2.5, Harris et al., 2020; SciPy 1.18, Virtanen et al., 2020; matplotlib 3.11, Hunter, 2007) and R 4.3.3 (R Core Team, 2024) with glmmTMB 1.1.8 (Brooks et al., 2017).

## 3. Results

### 3.1 Moth activity in the trap network, 2018–2021

The traps recorded 977, 1,188 and 2,735 males in the three seasons (Table S4). All ten traps in Catamarca recorded none in 2020–21, nor did the two San Rafael traps. In Mendoza, trap-seasons in the eastern oasis had higher capture rates than those of Maipú–Luján (median 0.32 against 0.06 moths trap⁻¹ d⁻¹ between 1 December and 15 March; maximum 5.1), and 7 of 26 Maipú–Luján trap-seasons caught nothing, against 2 of 20 in the east (Figure 1a, g). Captures were also substantial in the Uco Valley (median 0.54) and in the Tulum valley of San Juan, where a single trap at Cochagual caught 474 males in 2018–19. Median capture rates rose between 2018–19 and 2020–21 in every region with data, but the set of vineyards changed between seasons and only a handful of traps were repeated, so a trend cannot be inferred.

Capture rates were not clearly associated with any of the spatial covariates (Table S2). In the mixed models (60 trap-seasons at 53 vineyards, with season as a fixed effect), the proportion of perennial crops had rate ratios of 0.82 and 0.75 per standard deviation within 0.5 and 1 km (95% confidence intervals 0.46–1.46 and 0.42–1.34) and of 1.06 and 1.27 within 2 and 3 km (0.57–1.95 and 0.69–2.33; p ≥ 0.33 at every radius). Distance from Maipú (rate ratios 1.23–1.32) and the number of insecticide applications (0.98–1.05) had confidence intervals that included one at every scale. Within seasons the association with crop cover changed sign, with Spearman correlations at 1 km of 0.31 in 2018–19 (n = 20), −0.56 in 2019–20 (n = 22; p = 0.006) and 0.02 in 2020–21 (n = 18). Growers who saw more moths may have sprayed more often, so the spray coefficient does not measure treatment efficacy.

### 3.2 Observed flights against degree-day forecasts and official alerts

Calendar assignment identified 26 region–season–flight peaks, 22 of them in regions with a weather station (Figure 1c–f; Table S3). With station temperature accumulated from 1 July, the 2019 thresholds forecast every one of these flights early, by a median of 34 days (interquartile range 29–42): 32 days for the second flight (n = 7), 29.5 for the third (n = 6) and 38 for the fourth (n = 9), with regional medians of 33–37 days (Figure 1b). Accumulation from 1 September with the sine method reduced the median offset to 24.5 days (17–33), and NASA POWER gave 34 days with the daily mean from 1 July (n = 22, without the Uco Valley). The 2015 thresholds forecast the same flights a median of 10.5 days early with the daily mean from 1 July, the rule used to fit them, and 1.5 days late with the sine method from 1 September (interquartile range −5.2 to +6.5; mean absolute error 6.8 days). In Maipú–Luján in 2020–21, for example, the second-flight peak of 4 December came 33 days after the 2019 forecast and 2 days after the 2015 forecast with the sine rule. In the Uco Valley the first flight peaked on 2 November, and forecasts from the cold NASA POWER cell fell 8–128 days after the first and second peaks.

The official alerts were close to the observed peaks, partly because the same alerts were used to assign the peaks. For the 13 flights with both an alert and a station forecast, the peak fell a median of 4 days before the start of the alert window (interquartile range 0–6 days before; mean absolute difference 7.4 days), and the absolute error of the alerts was smaller than that of the 2019 thresholds run from 1 July (Wilcoxon signed-rank test, p < 0.001) but not different from that of the 2015 thresholds with the sine rule (p = 0.64). With peaks assigned to the fixed dates alone, the alerts still began a median of 3 days after the peaks, but their mean absolute difference rose to 12.5 days (n = 16); it remained smaller than that of the 2019 thresholds (38.6 days; p < 0.001) and was similar to that of the 2015 thresholds with the sine rule (11.0 days; p = 0.12). In the Uco Valley the second and third peaks fell 2 days before the alert windows began.

### 3.3 Robustness of the forecast error and local thresholds

The early bias did not depend on the analytical choices (Table S1). Across peak thresholds of 10–20% and assignment windows of ±30–45 days, the median offset of the 2019 thresholds with station temperature and the daily mean from 1 July ranged from 33.5 to 34 days; a ±60-day window, which admitted more distant peaks, raised it to 42 days. Assigning peaks to the fixed dates alone added two peaks, reassigned two of the 26 and gave median offsets of 37 days for the 2019 thresholds and 2 days for the 2015 thresholds with the sine rule (mean absolute error 8.9 days; n = 24). Pairing each peak with the nearest forecast gave median offsets between −4 and +10 days for every combination of input and threshold set. Consecutive flights were 25–60 days apart (median 41 days; Table S3). With a bias of a month, the nearest forecast is often that of the following flight, and a large early bias becomes an apparent small error of either sign. Smoothing windows of 7–21 days, limiting the smoothed rate to the reading period and normalising each trap by its seasonal total changed the median offset of the 2019 thresholds by at most 3.5 days (Appendix S2).

Thermal time at the observed peaks was consistently above the 2019 thresholds and close to the 2015 thresholds when accumulated with the sine method from 1 September (Figure 2b). With that rule, local thresholds for the second to fourth flights were 1,208, 2,039 and 2,882 degree-days, within 4–39 degree-days of the 2015 values; with the daily mean from 1 July they were 1,415, 2,225 and 3,091. In leave-one-region-out and leave-one-season-out validation their mean absolute error was 8.7–9.1 days, against 6.8 days for the 2015 thresholds with the sine rule and 25.5–35 days for the 2019 thresholds.

**Figure 2.**
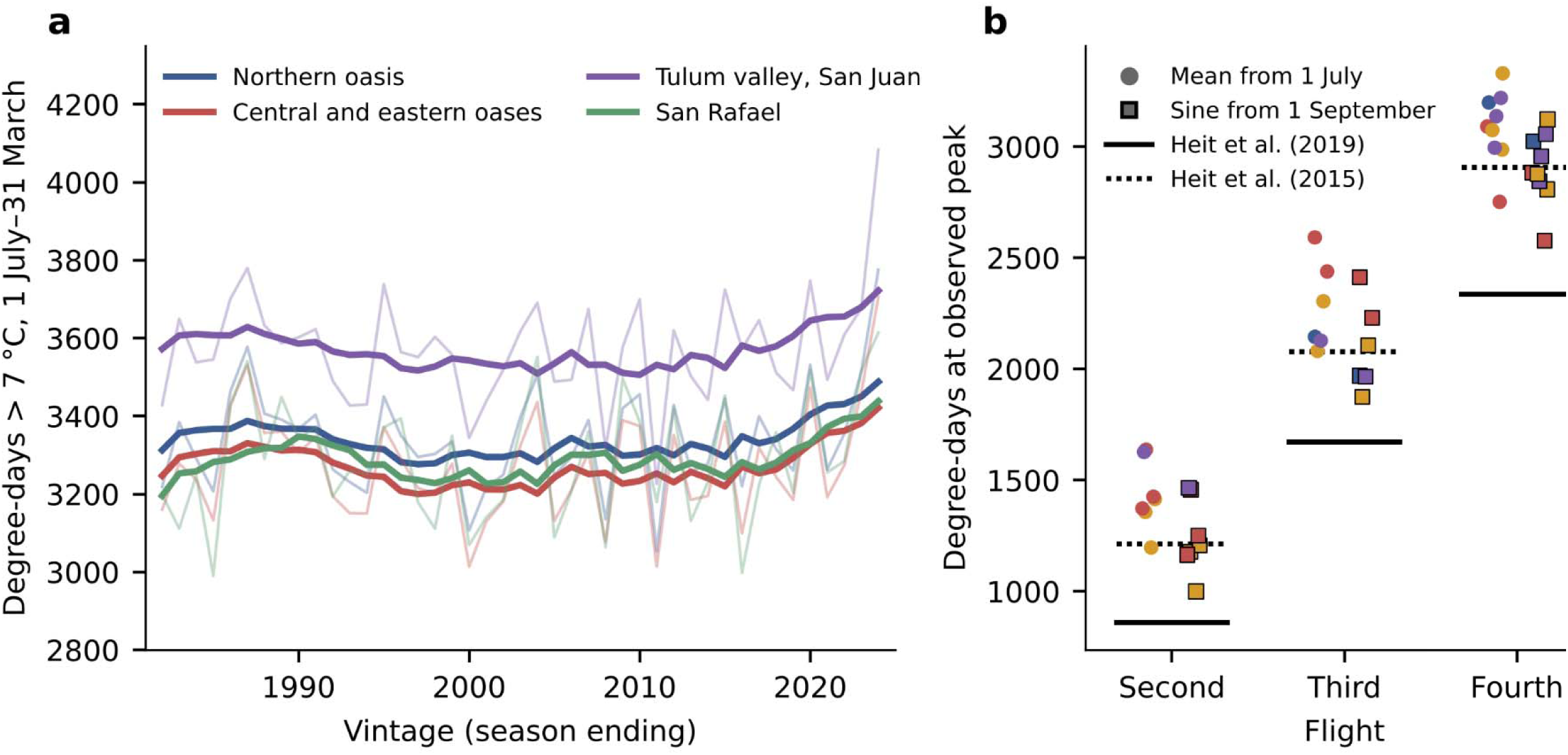
(a) Degree-days above 7 °C accumulated from 1 July to 31 March, NASA POWER daily temperature, seasons 1981–82 to 2023–24, for four oases; thin lines are single seasons and thick lines nine-season running means. (b) Degree-days accumulated at the observed peaks of the second to fourth flights, 2018–19 to 2020–21, from the nearest weather station with the daily mean from 1 July (circles) and the sine method from 1 September (squares), coloured by region as in Figure 1; horizontal lines mark the thresholds of Heit et al. (2019) (solid) and Heit et al. (2015) (dotted).

Dates of 50% cumulative capture fell a median of 1.5 days before the peaks and left the median offsets unchanged (34.5 and −1.5 days; n = 22). The start date explained most of the difference between the two rules: from the same start the sine method added a median of 8 degree-days to the daily mean from 1 September and 86 from 1 July, and with the daily mean from 1 September the 2015 thresholds were 2 days late and the 2019 thresholds 24.5 days early (Table S1). A horizontal cut-off at 30 °C lowered the degree-days at the peaks by a median of 3.5% (Appendix S2).

### 3.4 Thermal time, 1981–82 to 2023–24

Degree-days accumulated from 1 July to 31 March ranged between about 3,000 and 4,100 in the four oases (Figure 2a). With the 2015 thresholds and the sine method from 1 September, the modelled fourth flight reached 50% emergence before 31 March in 37–43 of the 43 seasons, with a median date of 8–22 March; with the local thresholds it did so in 38–43 seasons, and with the 2019 thresholds, which place it in late January or early February, in every season. Over the whole period the trend was small and not significant (8–23 degree-days per decade; Mann–Kendall p ≥ 0.34). Running means were flat or slightly declining until about 2013 and rose afterwards: seasons from 2014–15 onwards accumulated 71–105 degree-days more than those of 1981–82 to 2013–14 (Mann–Whitney p = 0.11–0.24; 78–127 degree-days and p = 0.05–0.19 against 1990–91 to 2013–14), and 2023–24 was the warmest season of the record at every site. The modelled fourth flight advanced by about 3 days between the two periods with the 2015 thresholds and by 3–5 days with the local thresholds.

### 3.5 Temperature inputs against station records

ERA5-Land reproduced day-to-day variation at the stations (r = 0.95–0.98 for daily mean temperature over the whole period and 0.91–0.96 in September–March) but was colder on average (Table 1; Figure 3a). In September–March its daily maximum was 1.3–3.3 °C below the station records at every station, whereas its minimum was warmer at San Martín, San Rafael and San Juan (by 0.5–1.2 °C) and colder at both Mendoza stations (by 1.5–2.3 °C). Its daily mean was therefore 0.0–2.8 °C colder, and it accumulated between 0.8% more and 17% fewer degree-days to 31 March than the four stations with complete records, with the largest deficit at Mendoza Aero (15–17%), and 22% fewer than Mendoza Observatorio in 2020–21. NASA POWER had smaller mean biases of either sign (−1.1 to +1.3 °C in September–March; Figure 3b).

**Figure 3.**
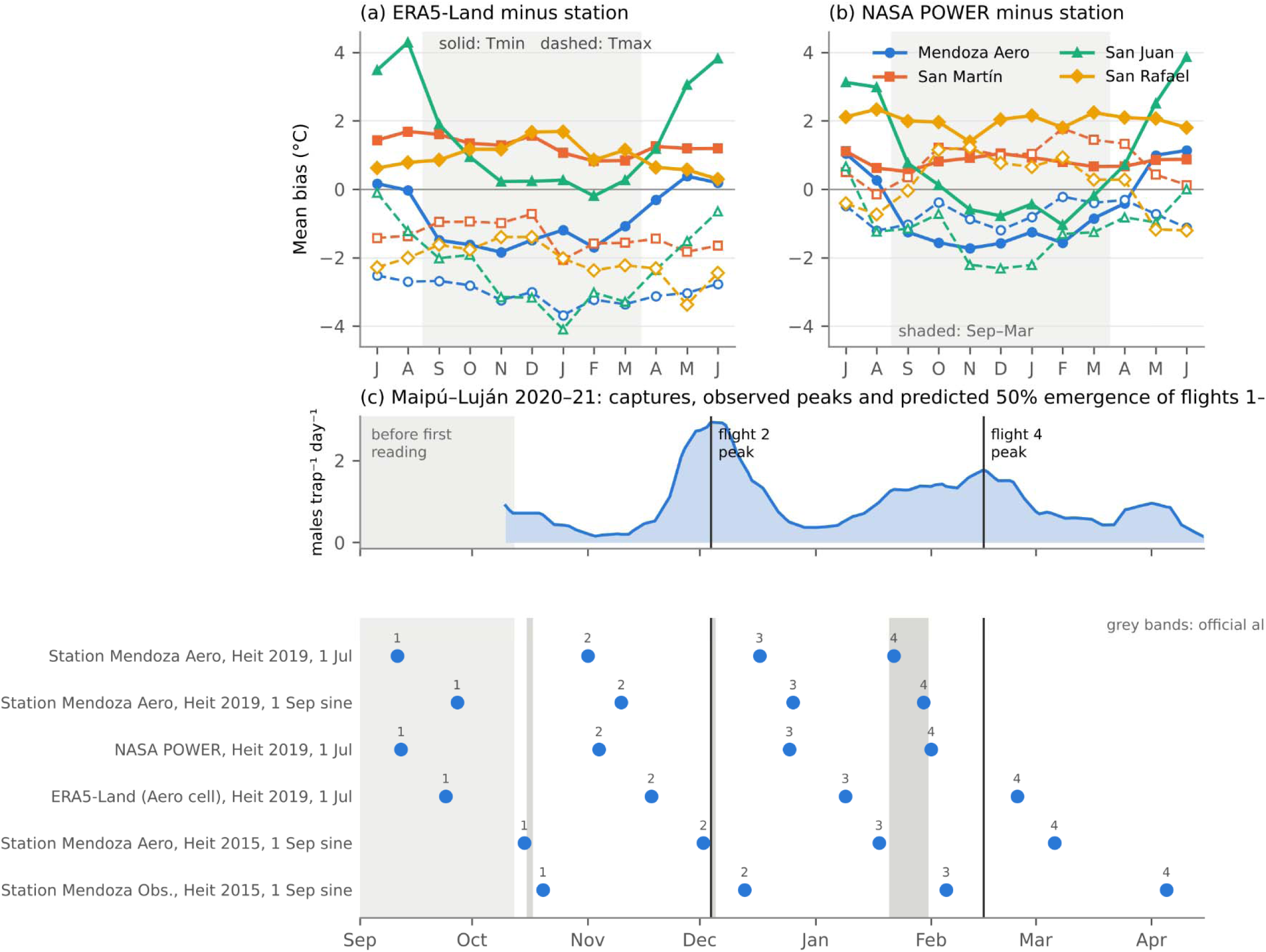
Temperature inputs against synoptic weather stations in the oases, 1 July 2018 to 30 June 2021. (a, b) Monthly mean bias (product minus station, UTC days) of daily minimum (solid lines) and maximum (dashed lines) temperature for ERA5-Land and NASA POWER at four stations; September–March shaded. (c) Mean capture rate in Maipú–Luján in 2020–21 (15-day running mean) with the observed peaks of flights 2 and 4 (vertical lines; flight 1 is censored before the first reading on 12 October), and dates of 50% emergence of flights 1–4 predicted with different temperature inputs, threshold sets and accumulation rules; grey bands, official alert windows.

**Table 1.** Daily temperature from ERA5-Land and NASA POWER against synoptic stations in the oases, September–March of 2018–19 to 2020–21 (Mendoza Observatorio from December 2019). MB, mean bias (product minus station, °C); RMSE, root mean square error (°C); r, Pearson correlation of daily mean temperature. Products are summarised over UTC days, as the station records. Elevations of station and ERA5-Land cell: Mendoza Aero 704 and 696 m, Mendoza Observatorio 827 and 1,071 m, San Martín 653 and 638 m, San Juan Aero 597 and 573 m, San Rafael Aero 753 and 754 m.

| **Station** | **Product** | **MB Tmin** | **MB Tmax** | **MB Tmean** | **RMSE Tmean** | **r Tmean** |
|---|---|---|---|---|---|---|
| Mendoza Aero | ERA5-Land | −1.5 | −3.1 | −2.3 | 2.7 | 0.96 |
|  | NASA POWER | −1.4 | −0.7 | −1.1 | 2.3 | 0.91 |
| Mendoza Observatorio | ERA5-Land | −2.3 | −3.3 | −2.8 | 3.0 | 0.96 |
|  | NASA POWER | −0.3 | +2.1 | +0.9 | 1.6 | 0.96 |
| San Martín | ERA5-Land | +1.2 | −1.3 | 0.0 | 1.5 | 0.95 |
|  | NASA POWER | +0.8 | +1.1 | +1.0 | 2.2 | 0.92 |
| San Juan Aero | ERA5-Land | +0.5 | −3.0 | −1.2 | 2.4 | 0.91 |
|  | NASA POWER | −0.3 | −1.6 | −1.0 | 2.6 | 0.88 |
| San Rafael Aero | ERA5-Land | +1.2 | −1.8 | −0.3 | 1.5 | 0.96 |
|  | NASA POWER | +1.9 | +0.7 | +1.3 | 2.3 | 0.93 |

Because ERA5-Land was colder, forecasts driven by station temperature were earlier than ERA5-Land forecasts. Across four stations, three seasons and four flights, ERA5-Land forecasts with the 2019 thresholds fell a median of 2 days after the station-driven ones (interquartile range −1 to 7; n = 48), but 15 days after them at Mendoza Aero, and NASA POWER forecasts fell a median of 4 days before them (−8 to 2). Correcting ERA5-Land by the cross-validated monthly bias reduced the median absolute difference from 5 to 2 days. With flights assigned by the alert calendar, ERA5-Land forecasts with the 2019 thresholds were early by a median of 27.5 days (interquartile range 18–33; n = 22), a paired median of 4 days less than the station-driven forecasts of the same flights; with the 2015 thresholds and the sine rule they were 10.5 days late (Figure 1b). GSOD flags derived maxima on 48–52% of the days at four stations and on every day at Mendoza Observatorio. In September–March, ERA5-Land maxima were 2.7–4.8 °C colder than the stations on days with a measured maximum but between 2.0 °C colder and 0.2 °C warmer on days with a derived one, which suggests that derived maxima are 2.5–3.4 °C too low. Correcting them raised the early bias of the 2019 thresholds from 34 to 40 days and the local thresholds by 5% (Appendix S2).

With station temperature neither accumulation rule removed the early bias of the 2019 thresholds (Figure 3c). With those thresholds, the input closest to the observed Maipú–Luján peaks was ERA5-Land at the cell nearest Mendoza Observatorio, 244 m above the station and 2.8 °C colder in September–March. It forecast the second and third flights within 10 days in every season but the fourth flight 16 and 50 days late in 2019–20 and 2020–21, so the cold input compensated for low thresholds only early in the season.

## 4. Discussion

### 4.1 Moth activity across the region

In 2018–2021, three or more peaks of male activity were detected in 9 of the 11 region–seasons with captures, and peaks were assigned to three or more flights in five of them (Table S3); all four flights were resolved only in the Uco Valley in 2020–21, the only season that covered the first flight. This shows reproducing populations at the monitored sites, consistent with the quarantine of whole departments in the 2020 and 2021 dispositions, but because the network was not a probability sample it does not show that such populations occur throughout each oasis. The absence of captures in San Rafael and Catamarca is consistent with the pest being absent or rare there at the time, although two to ten traps per region cannot establish absence. Because the vineyards were self-selected and treated, the counts index relative activity rather than population density.

Several features of the data may explain why spatial covariates explained little and why their association changed between seasons. The perennial-crop mask also includes other deciduous orchards and was mapped for 2022–2025, after the trapping seasons. Distance from Maipú is a poor proxy for time since colonisation when spread is human-mediated (Appendix S1). The spray count ignores product, timing and mating disruption, which itself suppresses captures. Few vineyards were repeated between seasons, so differences among sites are confounded with differences among years, and relevant features may act at scales finer than 0.5 km, such as neglected vineyards, wineries or bin-storage areas next to the trap.

Landscape-scale effects of host availability should be tested with a design that repeats sites.

### 4.2 Sources of the forecast error

The trap data permit an independent test of the degree-day thresholds fitted for Mendoza, and three results locate the error. First, the 2019 thresholds forecast every observed flight about a month early with station or NASA POWER temperature, and ERA5-Land forecasts fell only a median of 2 days after the station-driven ones. A warm bias of reanalysis minima in the cold-air pools of the oases does not explain this, because ERA5-Land maxima were 1.3–3.3 °C colder than the stations and its forecasts were, if anything, later. Second, thermal time at the observed peaks matched the earlier set of the same group (Heit et al., 2015) when accumulated from 1 September, and our local thresholds reproduced that set within 40 degree-days. The 2019 set is 200–570 degree-days lower, although both sets were fitted to the same three seasons of official trapping and to temperature interpolated from the same stations. A later start removes a nearly constant 186–209 degree-days (Section 3.3), whereas the gap between the sets grows from 195 degree-days at the first flight to 352, 407 and 569 at the second to fourth; the growing part must come from the fitting or from the interpolated temperature. With its own rule the 2015 set was 10.5 days early, so its agreement from 1 September reflects two differences that offset each other: the later start, and the difference between interpolated and station temperature, which we could not compare directly. Third, the apparent size of the error depends on how peaks are matched to flights. Nearest pairing shrinks any bias larger than about half the interval between flights. Validations should assign flights independently of the model, for instance from an alert calendar or the sequence of flights within a season, and report the rule used. The missing upper threshold matters little here (a cut-off at 30 °C removed 3.5% of the degree-days at the peaks). Stations at airports and in towns may be warmer by day than irrigated vineyards, while derived maxima make station-driven forecasts late; neither effect can be measured without stations inside vineyards.

The official alerts began a median of 4 days after the observed peaks, closer than any forecast except the 2015 thresholds with the sine rule, although using them to assign the peaks favours them; with fixed dates their mean absolute difference rose from 7.4 to 12.5 days. Their method is published only in outline. A technical committee of SENASA, ISCAMEN and INTA sets them from the official trap network and field surveys (Gobierno de Mendoza, 2016). For another tortricid, Grapholita molesta, ISCAMEN cites trap captures, degree-days per zone and host phenology (Gobierno de Mendoza, 2023); we found no equivalent description for L. botrana. Part of this agreement therefore reflects observation rather than forecasting. An alert that starts a few days after the male peak is late for ovicides and insect growth regulators, but can still be timely for larvicides aimed at newly hatched larvae, because mating, oviposition and embryonic development follow the peak by several days (Ioriatti et al., 2012); ISCAMEN states that its G. molesta alert dates are intended for larvicides (Gobierno de Mendoza, 2023). For scale, a forecast 34 days early would need an input about 3 °C warmer than the vineyard air from July to November, because the stations accumulate 12–13 degree-days a day in October and 17–18 in November. Inputs at a single site differed by up to two weeks, with signs that changed between oases, so the input still matters for operational forecasts even though it does not explain their systematic bias.

Thermal time was higher after the mid-2010s, although neither the long-term trend nor the difference between periods was significant (Section 3.4). In Europe, warming has advanced the flights of L. botrana and allowed additional generations in Spain (Martín-Vertedor et al., 2010), and it is expected to shift the balance between grapevine pests and their natural enemies (Reineke & Thiéry, 2016). With the thresholds that best matched the observed flights, the fourth flight reached 50% emergence in March in most seasons (median 8–22 March) and after 31 March in a few. Further warming is therefore more likely to bring the fourth flight forward and lengthen late-season activity, or to make a partial fifth generation possible, than to add a full generation. Further peaks were already recorded in a Maipú vineyard in early March 2013 and late March 2014, the latter interpreted as a possible fifth flight (Dagatti & Becerra, 2015). The modelled fourth flight advanced only about 3 days despite 71–105 additional degree-days, because the extra heat is spread over July–March and a single midsummer day adds 18–21 degree-days above 7 °C at the stations. The model is also purely thermal and ignores the photoperiodic induction of pupal diapause that ends the last generation (Roditakis & Karandinos, 2001; Benelli et al., 2023a). Demographic models with temperature-dependent mortality and fecundity (Gutierrez et al., 2012; Gilioli et al., 2016) would be needed to translate thermal time into population growth.

### 4.3 Implications for management

Four practical points follow. First, the thresholds of Heit et al. (2019), run on station or reanalysis temperature with either accumulation rule, forecast flights weeks before they occurred. Until a revised set is fitted with several seasons that cover the first flight, the local thresholds estimated here are a provisional choice, accumulated from station temperature with the sine method from 1 September: 1,208, 2,039 and 2,882 degree-days for flights 2–4, or 1,267, 2,148 and 3,011 after correcting derived maxima (Section 3.5; Appendix S2.5). They should be recalibrated before use with stations that measure the daily maximum, and their cross-validated error of about 9 days is still large for timing ovicides. The 2015 set gives similar dates from 1 September only because two differences offset each other, so it should not be run from that date as if that were its own rule. Any set should be distributed with its temperature source and accumulation rule. Second, ERA5-Land or another gridded product should be corrected cell by cell against a station in the same oasis. A monthly bias correction estimated from two other seasons brought ERA5-Land forecasts to within a median of 2 days of the station-driven ones; a fixed offset is not recommended, because its sign and size changed between oases. Third, weather stations inside the irrigated vineyards, rather than at airports and in towns, are part of the infrastructure a forecasting system needs. Fourth, publishing the official trap counts in the minimal format proposed in Section 5 would allow thresholds to be refitted with several seasons covering the first flight and checked independently.

### 4.4 Limitations

The trap network was not designed as a survey. Vineyards were self-selected, changed between seasons and followed their own control programmes, and only one season covered the first flight. The share of each vineyard under mating disruption was not known; disruption lowers trap captures (Ioriatti et al., 2011) and could flatten or shift apparent peaks. Some region–seasons rested on very few traps. Maipú–Luján had three vineyards in 2020–21, and its 15 February peak (2,577 degree-days with the sine rule), 25 days after the third-flight alert and 18 days before the fourth-flight date, was assigned to the fourth flight; without it the local fourth-flight threshold would be 2,919 instead of 2,882 degree-days. The northern oasis had a single vineyard that season and contributed two of the 22 peaks. The alert calendar used for assignment draws partly on trap observations (Gobierno de Mendoza, 2016), but the early bias of the 2019 thresholds changed little with fixed dates. Local thresholds rest on 22 region–flight observations, and their fourth-flight value moved by about 100 degree-days with the weighting of traps (Appendix S2), so they are provisional. The stations are at airports or in towns, none is in the Uco Valley, and half of their maxima are derived, which makes station-driven forecasts late; the early bias of the 2019 thresholds is, if anything, underestimated. Training system (overhead parral or vertical trellis), irrigation and temperatures above about 32 °C, which may slow development rather than speed it, were not represented.

## 5. Conclusions

The more recent degree-day thresholds for L. botrana in central-western Argentina forecast the second to fourth male flights of 2018–2021 about a month early with weather-station and NASA POWER temperature; ERA5-Land forecasts differed from the station-driven ones by a median of 2 days, though by about two weeks at one station. Thresholds re-estimated from grower trap networks and accumulated with the sine method from 1 September agreed with the observed peaks within about a week. They are a provisional alternative, to be recalibrated before use with stations that measure the daily maximum. An earlier set from the same group gave similar dates from 1 September only because two differences offset each other. The error lies in the threshold set and its accumulation rule rather than in the temperature input, and its apparent size depends on how peaks are matched to flights, which validation studies should report. No moths were caught in San Rafael or Catamarca. Release of the official trap registers would allow the spread of the moth and the calibration of phenology models to be tested properly, for instance as weekly male counts per district or 5 km cell with the number of active traps, the share of the area under mating disruption and the regulatory status of each unit, published each season under an open licence with trap coordinates generalised and growers’ identities withheld.

## Data availability statement

The pseudonymised trap table (trap-season, region, date, number of males, coordinates rounded to 0.01°), the digitised annexes, the official alert calendar, the spray counts, the perennial-crop mask, the analysis and figure scripts and the script used to download the public weather series are deposited in Zenodo (https://doi.org/10.5281/zenodo.24756943) under an embargo until December 2028; the editors and reviewers can be given access to the files on request. Growers’ identities are withheld.

SENASA dispositions are available from the Boletín Oficial de la República Argentina, district polygons from OpenStreetMap contributors (ODbL), vine parcels from IDE Mendoza, Sentinel-2 Level-2A data from the Earth Search catalogue (Element 84), station records from the NOAA Global Summary of the Day and GHCN-Daily, ERA5-Land from the Copernicus Climate Data Store (here accessed through the Open-Meteo archive API) and NASA POWER from its daily API.

## Conflict of interest statement

The authors declare no conflict of interest.

## Use of generative artificial intelligence

Claude (Anthropic; Claude Opus 5.5, 2026) was used, under the direction of the authors, to write and run analysis code, to check internal consistency and the reference list against primary sources, and for language editing. The authors checked all code, results and text and take full responsibility for the content of the article.

## Acknowledgements

We thank the growers who hosted traps and the technicians of the Centros de Desarrollo Vitícola who read them. Weather data were obtained from the NASA Langley Research Center POWER Project, funded through the NASA Earth Science/Applied Science Program; ERA5-Land was generated using Copernicus Climate Change Service information; and the perennial-crop mask contains modified Copernicus Sentinel data (2022–2025).

## Funding statement

This work was supported by Instituto Nacional de Tecnología Agropecuaria (INTA) under grants 2023-PD-L01-I106 and 2023-PD-L01-I085, and by the Consejo Federal de Ciencia y Tecnología (COFECyT) under project PEBIOR-2016.

## Supporting information

### Appendix S1. Regulatory footprint of Lobesia botrana in Mendoza, 2013–2014

#### S1.1 Regulatory records

Under the rules in force during the study period, a quarantine area was a 1 km radius around a multiple detection, a single capture outside it defined a contingency area, a district was quarantined in full when quarantine circles covered at least 60% of its vineyards, and areas were lifted after two seasons without detections (SENASA, 2012, 2019). Each periodic disposition replaced the previous list; its Annex I named the districts quarantined in full and tabulated the traps defining the remaining 1 km foci, and Annex II listed the traps defining contingency areas.

We transcribed every row of the image annexes of Disposiciones 3/2013 and 7/2014 (SENASA, 2013, 2014), checked coordinates by point-in-polygon against the stated department, removed inconsistent rows and duplicates, classified districts as quarantined in full, holding listed foci or holding contingency points only, and joined them to 193 district polygons (administrative boundaries tagged as districts) from OpenStreetMap (OpenStreetMap contributors, 2026). Later dispositions (SENASA, 2020, 2021) were read for department- and district-level status. A stratified random sample of 60 rows, compared field by field with the source images, contained no errors in department, district or coordinates (two-sided 95% Clopper–Pearson upper bound 6%; Clopper & Pearson, 1934).

To test the conversion rule, we computed, for each district that held listed foci in 2013 and was not yet quarantined in full, the share of its vineyard area lying within 1 km of a 2013 focus. Vineyard area was taken from the vine parcels of the provincial land cadastre (66,083 parcels; IDE Mendoza, 2026), assigned to districts by their centroids. The probability of full quarantine in 2014 was modelled by logistic regression with coverage, the number of listed foci, or both as predictors, in the 43 districts with at least 20 ha of vineyard in the cadastre. The cadastre describes current vineyards rather than those of 2013, and the test uses only the foci listed in 2013, not detections made during the 2013–14 season.

#### S1.2 The regulatory footprint, 2013–2014

Of 333 coordinate rows transcribed from Disposición 3/2013 and 513 from Disposición 7/2014, 98% and 90% fell inside the department stated in the same row; most inconsistencies in 2014 reflected a misalignment between Lavalle and the Uco Valley in the source tables. After removing inconsistent rows and duplicates, 787 points remained: 244 quarantine foci and 79 contingency points in 2013, and 422 foci and 42 contingency points in 2014 (Figure S1a).

Under the rule, foci are replaced by a district-level designation once circles cover 60% of a district’s vineyards, so point distributions are not comparable between dispositions; the near absence of points around Maipú, where the pest was first detected, reflects this. Districts quarantined in full rose from 57 to 95, 26 of them having held listed foci in 2013, and districts under any quarantine rose from 109 to 139 (all listings; Figure S1b counts only the districts matched to a polygon). Conversion increased with the share of vineyard area covered by the 2013 foci (odds ratio 1.66 per 10 percentage points, 95% CI 1.12–2.46; n = 43), but only 4 districts reached 60% coverage, and 18 of the 21 converted districts that could be analysed were below that threshold. The number of listed foci predicted conversion as well as coverage did. The 33 districts listed for the first time in 2014 lay mainly in Lavalle (13), Las Heras (5), San Martín (5), Tunuyán (4) and Guaymallén (3), and the 2014 annex included the first contingency points in San Juan.

#### S1.3 What the quarantine annexes record

The coordinate annexes list regulatory trap locations, not all detections, and their replacement and district-conversion rules bias direct comparisons of points between years: the median distance of listed points from the Maipú centroid rose from 49 to 68 km between 2013 and 2014, largely because core districts were converted to whole-district quarantine. District tallies are also shaped by the conversion rule, since 26 of the 38 districts added to full quarantine had already held foci; the 33 districts listed for the first time are the better indicator of geographic expansion. Changing surveillance effort and the spread of mating disruption, which suppresses pheromone-trap captures (Ioriatti et al., 2011; Benelli et al., 2023b) and coincided with a fall in provincial captures from 468,772 in 2016 to 23,717 two seasons later (Gobierno de Mendoza, 2018), further limit what the annexes say about the occupied range.

Conversions in 2014 were only loosely tied to the 60% criterion as it can be reconstructed from the 2013 foci, which reinforces that district counts track regulatory decisions rather than the extent of the pest.

Adults rarely fly more than 80–100 m (Benelli et al., 2023a), so expansion over tens of kilometres within a year implies transport of grapes, bins or equipment, as inferred for Chile and northern Patagonia (Benelli et al., 2023a; González, 2023). Combined with the suitability analysis of Heit et al. (2019), the digitised annexes could support tests of whether new quarantine districts were closer to wineries, roads or earlier foci than expected by chance.

The transcription of the regulatory annexes was verified against the source images and department boundaries, but not against the original trap registers, which only SENASA and ISCAMEN hold. Only two dispositions with coordinate annexes were digitised, and the test of the district-conversion rule relies on current vineyard parcels and on the foci listed in 2013 only; districts of Guaymallén and Las Heras whose vineyards have since been urbanised could not be analysed.

---

**Figure S1.**
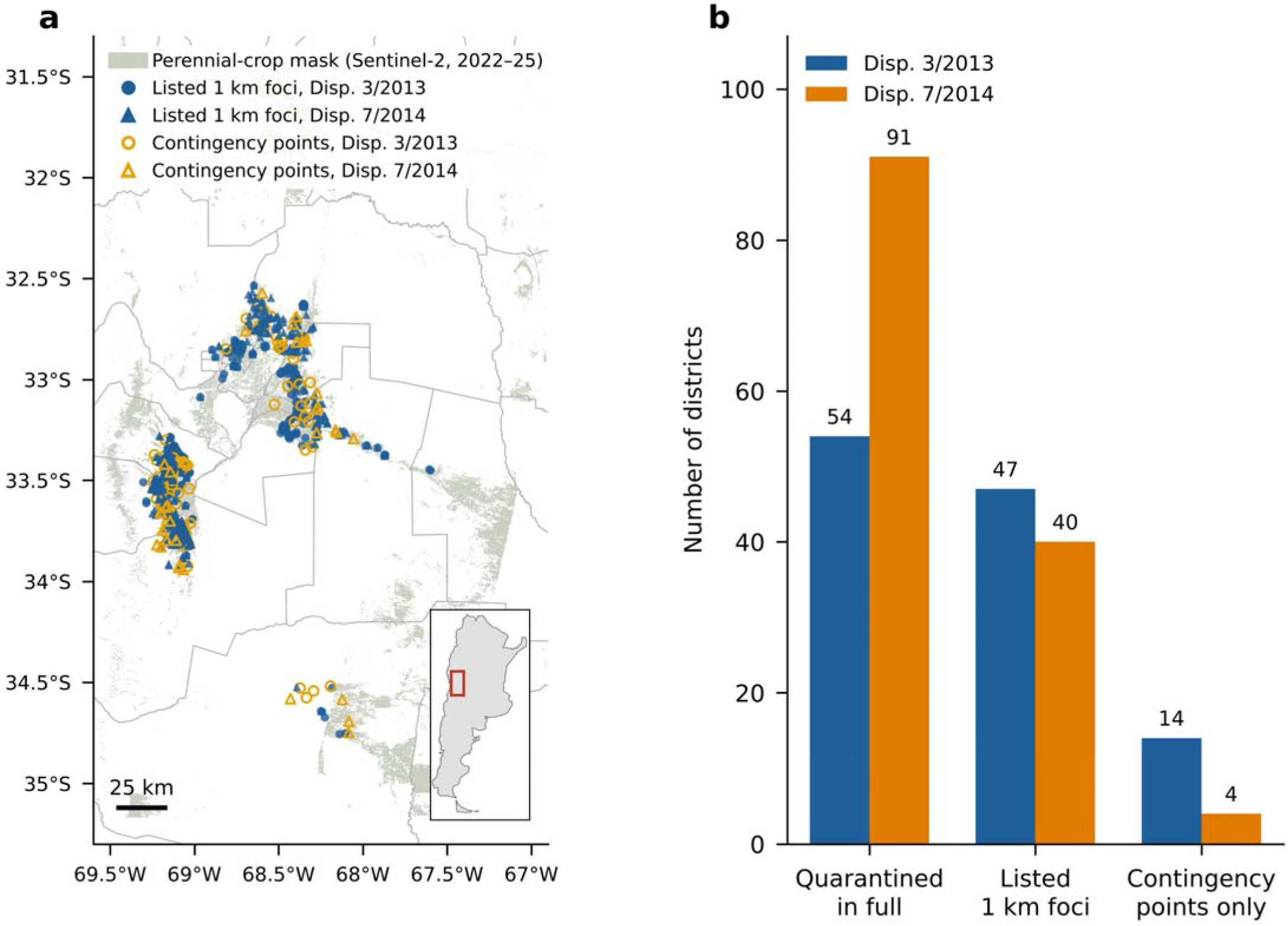
(a) Listed 1 km foci (filled) and contingency points (open) in the coordinate annexes of SENASA Disposiciones 3/2013 (circles) and 7/2014 (triangles), over the perennial-crop mask (Sentinel-2, 2022– 25). Districts quarantined in full are not represented by points. (b) Number of districts matched to a district polygon, by regulatory status in each disposition. The inset locates the study area in Argentina; scale bar 25 km. Joined to district polygons from OpenStreetMap, 115 districts listed in 2013 and 135 in 2014 were matched, while 7 listings in 2013 and 14 in 2014 (including 7 districts of San Juan listed without a district name) were not; the polygons come from a community-maintained layer that can differ from the official district layer, so these counts are approximate. Districts quarantined in full or holding listed foci held 47% of the perennial-crop mask lying within the district polygons (1,852 km²) in 2013 and 55% in 2014 (Figure S2). By 2020–2021 the annexes listed every department of the northern, eastern and central oases as quarantined in full, together with three districts of San Rafael and 12 departments of San Juan (SENASA, 2020, 2021), so the regulatory record no longer resolves the distribution of the pest within the main oases.

**Figure S2.**
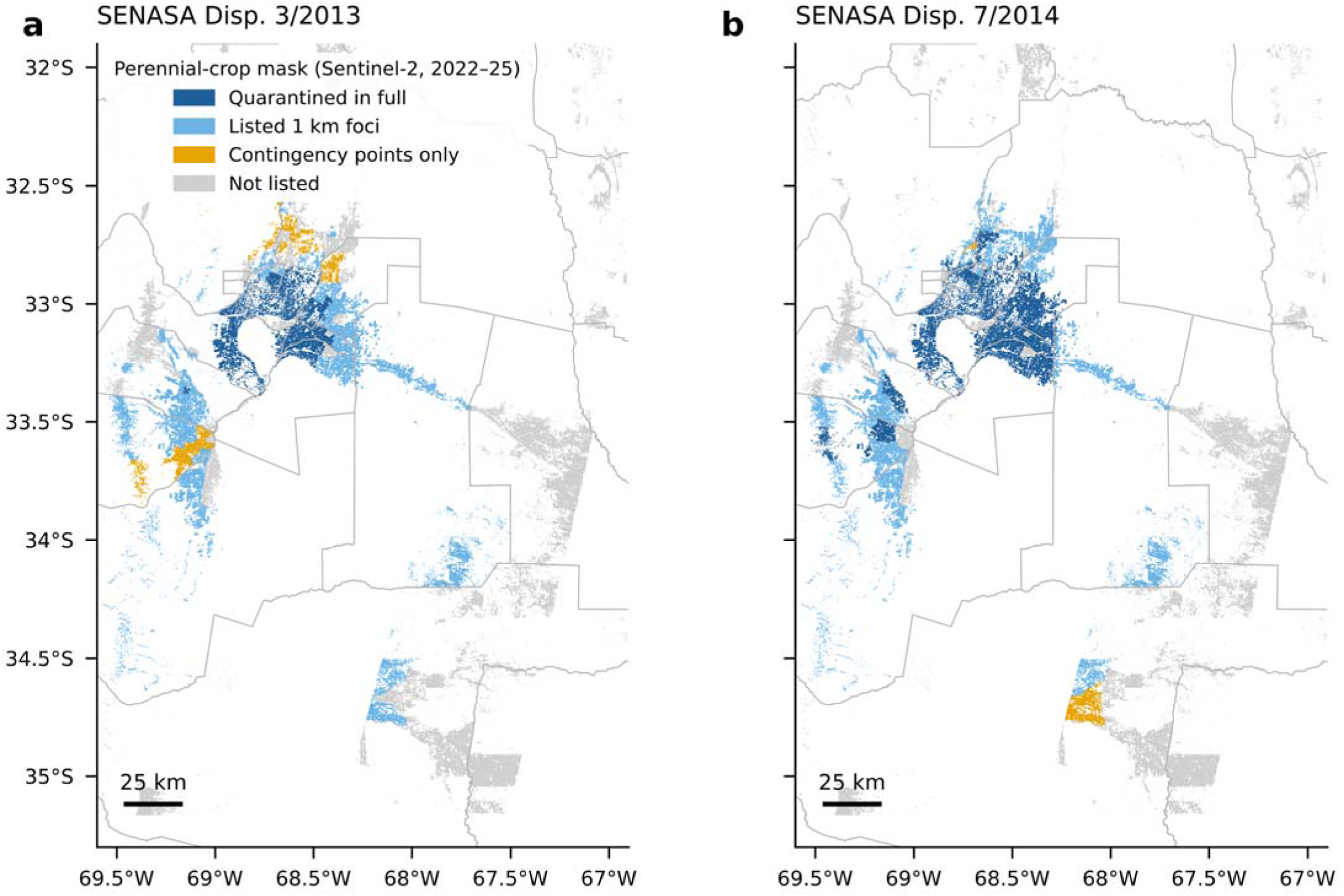
Regulatory status of districts in SENASA Disposiciones 3/2013 (a) and 7/2014 (b), shown on the pixels of the perennial-crop mask (Sentinel-2, 2022–25): quarantined in full, holding listed 1 km foci, holding contingency points only, or not listed. Listings that could not be matched to a district polygon (7 in 2013 and 14 in 2014) are not shown; polygons from OpenStreetMap. The colour scheme is safe for colour-vision deficiency; scale bar 25 km.

**Table S1.** Observed peak minus forecast date (days; positive values are early forecasts) by temperature input, threshold set, accumulation rule, flight-assignment rule and assignment window, with peaks defined at 15% of the seasonal maximum. Results with peak thresholds of 10% and 20% were identical to the second decimal place for calendar assignment. With fixed dates, peaks were assigned to the nearest of 15 October, 5 December, 28 January and 5 March within 30 days, without the alerts. n counts peaks with a forecast. NASA POWER rows include the Uco Valley flights; in that cell NASA POWER did not reach the thresholds of the third and fourth flights, nor that of the second flight of the 2015 set with the daily mean from 1 July, so n is 24 or 23. With wider windows a large peak can be the highest candidate for two flights; it is kept for the flight with the nearer calendar date, so n can fall. Q1 and Q3, quartiles; MAE, mean absolute error. Rows for the daily mean from 1 September and the sine method from 1 July (Section 3.3) are given for stations and calendar assignment within ±30 days only.

| Input and thresholds | Assignment | Window (± days) | n | Median | Q1 | Q3 | MAE |
|---|---|---|---|---|---|---|---|
| NASA POWER, 2015 set, mean from 1 Jul | Alert calendar | 30 | 23 | 6.0 | 2.0 | 15.0 | 13.3 |
| NASA POWER, 2015 set, mean from 1 Jul | Alert calendar | 45 | 21 | 6.0 | 1.0 | 16.0 | 17.2 |
| NASA POWER, 2015 set, mean from 1 Jul | Alert calendar | 60 | 21 | 14.0 | 4.0 | 44.0 | 29.8 |
| NASA POWER, 2015 set, mean from 1 Jul | Nearest forecast | 30 | 24 | 5.5 | 0.0 | 12.0 | 9.3 |
| NASA POWER, 2015 set, mean from 1 Jul | Nearest forecast | 45 | 24 | 5.5 | 0.0 | 12.0 | 9.3 |
| NASA POWER, 2015 set, mean from 1 Jul | Nearest forecast | 60 | 24 | 5.5 | 0.0 | 12.0 | 9.3 |
| NASA POWER, 2015 set, sine from 1 Sep | Alert calendar | 30 | 24 | -5.5 | -13.0 | 4.2 | 15.5 |
| NASA POWER, 2015 set, sine from 1 Sep | Alert calendar | 45 | 22 | -6.5 | -14.5 | 4.8 | 20.1 |
| NASA POWER, 2015 set, sine from 1 Sep | Alert calendar | 60 | 22 | 3.5 | -10.0 | 32.8 | 29.9 |
| NASA POWER, 2015 set, sine from 1 Sep | Nearest forecast | 30 | 28 | -4.0 | -10.0 | 6.0 | 8.6 |
| NASA POWER, 2015 set, sine from 1 Sep | Nearest forecast | 45 | 28 | -4.0 | -10.0 | 6.0 | 8.6 |
| NASA POWER, 2015 set, sine from 1 Sep | Nearest forecast | 60 | 29 | -4.0 | -10.0 | 6.0 | 10.2 |
| NASA POWER, 2019 set, mean from 1 Jul | Alert calendar | 30 | 24 | 32.0 | 25.5 | 39.0 | 35.5 |
| NASA POWER, 2019 set, mean from 1 Jul | Alert calendar | 45 | 22 | 34.0 | 22.5 | 39.8 | 37.2 |
| NASA POWER, 2019 set, mean from 1 Jul | Alert calendar | 60 | 22 | 38.5 | 27.0 | 69.5 | 51.3 |
| NASA POWER, 2019 set, mean from 1 Jul | Nearest forecast | 30 | 20 | -3.5 | -11.8 | 11.0 | 12.1 |
| NASA POWER, 2019 set, mean from 1 Jul | Nearest forecast | 45 | 21 | -3.0 | -11.0 | 11.0 | 13.3 |
| NASA POWER, 2019 set, mean from 1 Jul | Nearest forecast | 60 | 21 | -3.0 | -11.0 | 11.0 | 13.3 |
| NASA POWER, 2019 set, sine from 1 Sep | Alert calendar | 30 | 24 | 20.0 | 12.0 | 28.5 | 23.1 |
| NASA POWER, 2019 set, sine from 1 Sep | Alert calendar | 45 | 22 | 21.0 | 9.0 | 30.8 | 26.3 |
| NASA POWER, 2019 set, sine from 1 Sep | Alert calendar | 60 | 22 | 28.5 | 17.2 | 55.8 | 40.0 |
| NASA POWER, 2019 set, sine from 1 Sep | Nearest forecast | 30 | 22 | 7.5 | -5.0 | 12.8 | 11.6 |
| NASA POWER, 2019 set, sine from 1 Sep | Nearest forecast | 45 | 22 | 7.5 | -5.0 | 12.8 | 11.6 |
| NASA POWER, 2019 set, sine from 1 Sep | Nearest forecast | 60 | 22 | 7.5 | -5.0 | 12.8 | 11.6 |
| Station, 2015 set, mean from 1 Jul | Alert calendar | 30 | 22 | 10.5 | 4.2 | 15.0 | 11.4 |
| Station, 2015 set, mean from 1 Jul | Alert calendar | 45 | 20 | 10.5 | 3.8 | 16.8 | 15.6 |
| Station, 2015 set, mean from 1 Jul | Alert calendar | 60 | 21 | 12.0 | 8.0 | 52.0 | 29.9 |
| Station, 2015 set, mean from 1 Jul | Nearest forecast | 30 | 24 | 6.5 | -0.2 | 12.0 | 9.7 |
| Station, 2015 set, mean from 1 Jul | Nearest forecast | 45 | 24 | 6.5 | -0.2 | 12.0 | 9.7 |
| Station, 2015 set, mean from 1 Jul | Nearest forecast | 60 | 24 | 6.5 | -0.2 | 12.0 | 9.7 |
| Station, 2015 set, sine from 1 Sep | Alert calendar | 30 | 22 | -1.5 | -5.2 | 6.5 | 6.8 |
| Station, 2015 set, sine from 1 Sep | Alert calendar | 45 | 20 | -1.5 | -6.0 | 7.8 | 11.5 |
| Station, 2015 set, sine from 1 Sep | Alert calendar | 60 | 21 | 2.0 | -3.0 | 40.0 | 23.0 |
| Station, 2015 set, sine from 1 Sep | Nearest forecast | 30 | 26 | 0.0 | -5.2 | 7.0 | 7.3 |
| Station, 2015 set, sine from 1 Sep | Nearest forecast | 45 | 26 | 0.0 | -5.2 | 7.0 | 7.3 |
| Station, 2015 set, sine from 1 Sep | Nearest forecast | 60 | 26 | 0.0 | -5.2 | 7.0 | 7.3 |
| Station, 2019 set, mean from 1 Jul | Alert calendar | 30 | 22 | 34.0 | 28.8 | 42.0 | 35.0 |
| Station, 2019 set, mean from 1 Jul | Alert calendar | 45 | 20 | 33.5 | 27.2 | 48.0 | 37.6 |
| Station, 2019 set, mean from 1 Jul | Alert calendar | 60 | 21 | 42.0 | 31.0 | 73.0 | 50.8 |
| Station, 2019 set, mean from 1 Jul | Nearest forecast | 30 | 17 | -3.0 | -13.0 | 4.0 | 11.6 |
| Station, 2019 set, mean from 1 Jul | Nearest forecast | 45 | 17 | -3.0 | -13.0 | 4.0 | 11.6 |
| Station, 2019 set, mean from 1 Jul | Nearest forecast | 60 | 17 | -3.0 | -13.0 | 4.0 | 11.6 |
| Station, 2019 set, sine from 1 Sep | Alert calendar | 30 | 22 | 24.5 | 16.8 | 32.8 | 25.5 |
| Station, 2019 set, sine from 1 Sep | Alert calendar | 45 | 20 | 24.5 | 16.0 | 39.0 | 28.9 |
| Station, 2019 set, sine from 1 Sep | Alert calendar | 60 | 21 | 32.0 | 21.0 | 62.0 | 41.3 |
| Station, 2019 set, sine from 1 Sep | Nearest forecast | 30 | 19 | 9.0 | -6.0 | 16.0 | 13.0 |
| Station, 2019 set, sine from 1 Sep | Nearest forecast | 45 | 20 | 10.0 | -5.5 | 16.0 | 14.3 |
| Station, 2019 set, sine from 1 Sep | Nearest forecast | 60 | 20 | 10.0 | -5.5 | 16.0 | 14.3 |
| Station, 2015 set, mean from 1 Sep | Alert calendar | 30 | 22 | -2.0 | -5.5 | 5.8 | 6.8 |
| Station, 2015 set, sine from 1 Jul | Alert calendar | 30 | 22 | 15.5 | 9.2 | 20.5 | 15.8 |
| Station, 2019 set, mean from 1 Sep | Alert calendar | 30 | 22 | 24.5 | 15.8 | 32.0 | 24.8 |
| Station, 2019 set, sine from 1 Jul | Alert calendar | 30 | 22 | 39.0 | 34.8 | 49.2 | 40.3 |
| NASA POWER, 2015 set, mean from 1 Jul | Fixed dates | 30 | 25 | 12.0 | 4.0 | 19.0 | 16.5 |
| NASA POWER, 2015 set, sine from 1 Sep | Fixed dates | 30 | 26 | 0.0 | -10.0 | 6.8 | 16.4 |
| NASA POWER, 2019 set, mean from 1 Jul | Fixed dates | 30 | 26 | 37.0 | 27.0 | 43.5 | 39.8 |
| NASA POWER, 2019 set, sine from 1 Sep | Fixed dates | 30 | 26 | 25.0 | 17.2 | 31.8 | 27.7 |
| Station, 2015 set, mean from 1 Jul | Fixed dates | 30 | 24 | 12.0 | 8.8 | 21.2 | 15.6 |
| Station, 2015 set, sine from 1 Sep | Fixed dates | 30 | 24 | 2.0 | -3.0 | 10.8 | 8.9 |
| Station, 2019 set, mean from 1 Jul | Fixed dates | 30 | 24 | 37.0 | 31.8 | 48.0 | 39.3 |
| Station, 2019 set, sine from 1 Sep | Fixed dates | 30 | 24 | 29.0 | 22.5 | 39.0 | 29.9 |

**Table S2.** Negative binomial mixed models of male captures between 1 December and 15 March (offset: log trap-days; season as a fixed effect and a random intercept for vineyard; 60 trap-seasons at 53 vineyards). Rate ratios are per standard deviation of each covariate; one model per radius of the perennial-crop proportion. With a random intercept for season instead, the rate ratios for the perennial-crop proportion were 0.89, 0.87, 1.53 and 1.62 at 0.5, 1, 2 and 3 km (p = 0.71, 0.68, 0.09 and 0.05), and the vineyard variance was estimated as zero at 2 and 3 km.

| Radius | Term | Rate ratio (95% CI) | p |
|---|---|---|---|
| 0.5 km | Perennial-crop proportion | 0.82 (0.46–1.46) | 0.49 |
| 0.5 km | Distance from Maipú | 1.32 (0.75–2.32) | 0.34 |
| 0.5 km | Insecticide applications | 1.04 (0.57–1.90) | 0.90 |
| 1 km | Perennial-crop proportion | 0.75 (0.42–1.34) | 0.33 |
| 1 km | Distance from Maipú | 1.30 (0.76–2.24) | 0.34 |
| 1 km | Insecticide applications | 1.05 (0.57–1.92) | 0.87 |
| 2 km | Perennial-crop proportion | 1.06 (0.57–1.95) | 0.85 |
| 2 km | Distance from Maipú | 1.24 (0.72–2.13) | 0.44 |
| 2 km | Insecticide applications | 1.01 (0.55–1.83) | 0.98 |
| 3 km | Perennial-crop proportion | 1.27 (0.69–2.33) | 0.44 |
| 3 km | Distance from Maipú | 1.23 (0.72–2.11) | 0.45 |
| 3 km | Insecticide applications | 0.98 (0.54–1.79) | 0.96 |

**Table S3.**
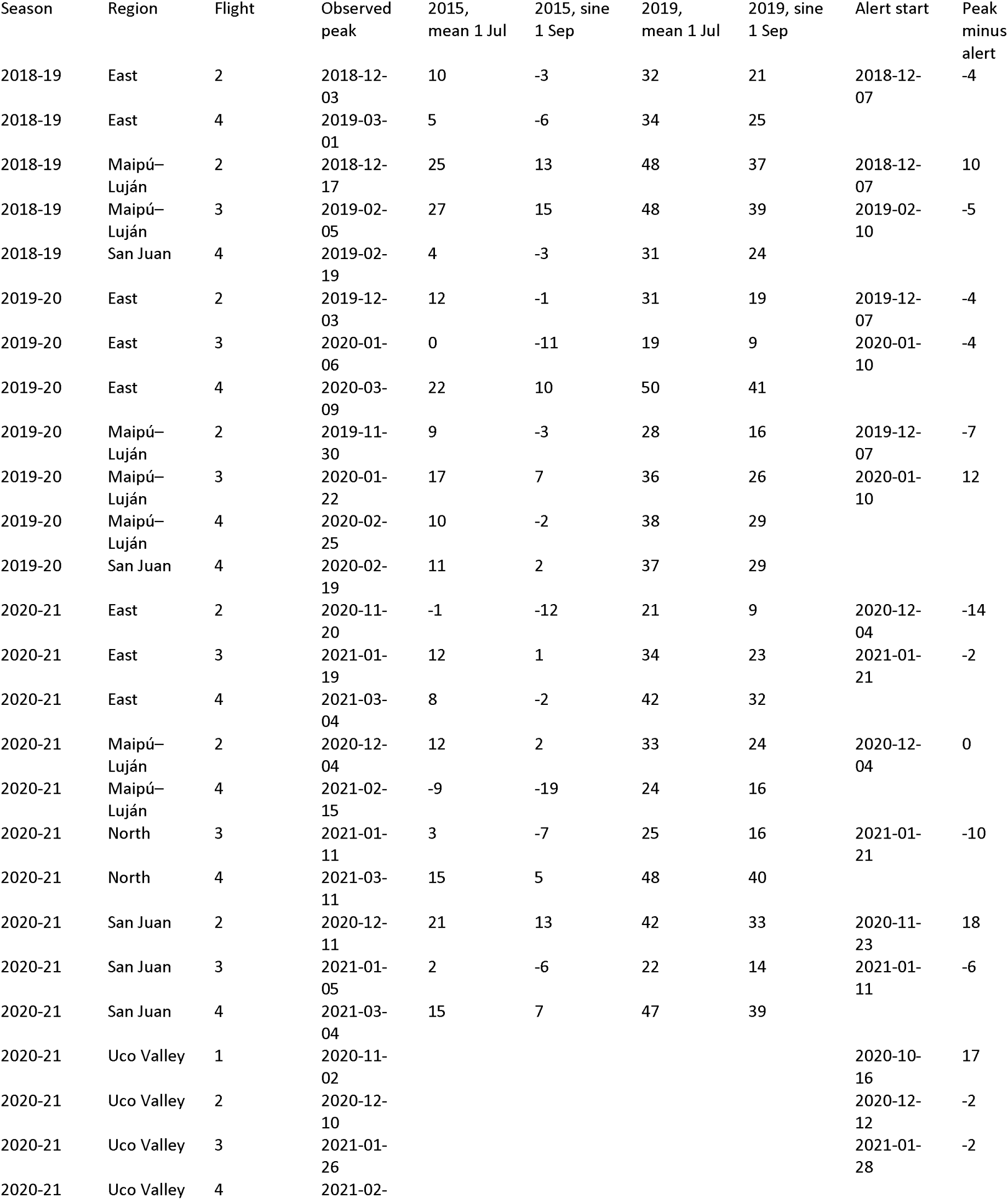
Flight peaks assigned with the official alert calendar, offsets of station-driven forecasts (observed peak minus forecast, days) by threshold set and accumulation rule, and start of the official alert window. The Uco Valley has no weather station. The fourth-flight peak of the northern oasis in 2020–21 falls 3 days after the last reading (Section 3.3).

| Season | Region | Flight | Observed peak | 2015, mean 1 Jul | 2015, sine 1 Sep | 2019, mean 1 Jul | 2019, sine 1 Sep | Alert start | Peak minus alert |
|---|---|---|---|---|---|---|---|---|---|
| 2018-19 | East | 2 | 2018-12-03 | 10 | -3 | 32 | 21 | 2018-12-07 | -4 |
| 2018-19 | East | 4 | 2019-03-01 | 5 | -6 | 34 | 25 |  |  |
| 2018-19 | Maipú–Luján | 2 | 2018-12-17 | 25 | 13 | 48 | 37 | 2018-12-07 | 10 |
| 2018-19 | Maipú–Luján | 3 | 2019-02-05 | 27 | 15 | 48 | 39 | 2019-02-10 | -5 |
| 2018-19 | San Juan | 4 | 2019-02-19 | 4 | -3 | 31 | 24 |  |  |
| 2019-20 | East | 2 | 2019-12-03 | 12 | -1 | 31 | 19 | 2019-12-07 | -4 |
| 2019-20 | East | 3 | 2020-01-06 | 0 | -11 | 19 | 9 | 2020-01-10 | -4 |
| 2019-20 | East | 4 | 2020-03-09 | 22 | 10 | 50 | 41 |  |  |
| 2019-20 | Maipú–Luján | 2 | 2019-11-30 | 9 | -3 | 28 | 16 | 2019-12-07 | -7 |
| 2019-20 | Maipú–Luján | 3 | 2020-01-22 | 17 | 7 | 36 | 26 | 2020-01-10 | 12 |
| 2019-20 | Maipú–Luján | 4 | 2020-02-25 | 10 | -2 | 38 | 29 |  |  |
| 2019-20 | San Juan | 4 | 2020-02-19 | 11 | 2 | 37 | 29 |  |  |
| 2020-21 | East | 2 | 2020-11-20 | -1 | -12 | 21 | 9 | 2020-12-04 | -14 |
| 2020-21 | East | 3 | 2021-01-19 | 12 | 1 | 34 | 23 | 2021-01-21 | -2 |
| 2020-21 | East | 4 | 2021-03-04 | 8 | -2 | 42 | 32 |  |  |
| 2020-21 | Maipú–Luján | 2 | 2020-12-04 | 12 | 2 | 33 | 24 | 2020-12-04 | 0 |
| 2020-21 | Maipú–Luján | 4 | 2021-02-15 | -9 | -19 | 24 | 16 |  |  |
| 2020-21 | North | 3 | 2021-01-11 | 3 | -7 | 25 | 16 | 2021-01-21 | -10 |
| 2020-21 | North | 4 | 2021-03-11 | 15 | 5 | 48 | 40 |  |  |
| 2020-21 | San Juan | 2 | 2020-12-11 | 21 | 13 | 42 | 33 | 2020-11-23 | 18 |
| 2020-21 | San Juan | 3 | 2021-01-05 | 2 | -6 | 22 | 14 | 2021-01-11 | -6 |
| 2020-21 | San Juan | 4 | 2021-03-04 | 15 | 7 | 47 | 39 |  |  |
| 2020-21 | Uco Valley | 1 | 2020-11-02 |  |  |  |  | 2020-10-16 | 17 |
| 2020-21 | Uco Valley | 2 | 2020-12-10 |  |  |  |  | 2020-12-12 | -2 |
| 2020-21 | Uco Valley | 3 | 2021-01-26 |  |  |  |  | 2021-01-28 | -2 |
| 2020-21 | Uco Valley | 4 | 2021-02-[illegible] |  |  |  |  |  |  |

**Table S4.** Monitored vineyards (one trap each), first and last readings, number of readings and total males caught, by season and region. Catamarca and San Rafael traps caught no males.

| Season | Region | Traps | First reading | Last reading | Readings | Males |
|---|---|---|---|---|---|---|
| 2018–19 | Maipú–Luján | 12 | 19 Nov 2018 | 29 Apr 2019 | 561 | 189 |
| 2018–19 | East | 5 | 19 Nov 2018 | 29 Apr 2019 | 216 | 198 |
| 2018–19 | San Juan | 5 | 22 Nov 2018 | 29 Apr 2019 | 163 | 590 |
| 2019–20 | Maipú–Luján | 11 | 9 Nov 2019 | 28 Apr 2020 | 230 | 587 |
| 2019–20 | East | 9 | 18 Nov 2019 | 27 Apr 2020 | 216 | 559 |
| 2019–20 | San Juan | 4 | 30 Dec 2019 | 16 Mar 2020 | 88 | 42 |
| 2020–21 | North | 1 | 2 Nov 2020 | 8 Mar 2021 | 37 | 115 |
| 2020–21 | Maipú–Luján | 3 | 12 Oct 2020 | 29 Apr 2021 | 89 | 440 |
| 2020–21 | East | 6 | 5 Nov 2020 | 29 Apr 2021 | 216 | 1,233 |
| 2020–21 | Uco Valley | 5 | 24 Sep 2020 | 29 Apr 2021 | 187 | 621 |
| 2020–21 | San Juan | 4 | 9 Nov 2020 | 29 Apr 2021 | 198 | 326 |
| 2020–21 | San Rafael | 2 | 16 Nov 2020 | 29 Apr 2021 | 96 | 0 |
| 2020–21 | Catamarca | 10 | 9 Nov 2020 | 29 Apr 2021 | 490 | 0 |

## Notes

https://doi.org/10.5281/zenodo.24756943

### Competing Interest Statement

The authors have declared no competing interest.

